# Acute social isolation attenuates nucleus accumbens responses during social fear retrieval

**DOI:** 10.64898/2026.11.30.770222

**Authors:** Paritosh Jaiswal, Shelly Pal Singh, Maya Lalzar, Shai Netser, Shlomo Wagner

**Author notes:** Corresponding author and lead contact: Shlomo Wagner. Equal contribution (Paritosh Jaiswal, Shelly Pal Singh).

## Abstract

Survival in social groups depends on neural systems integrating threat, safety, and contextual signals to generate adaptive behavioral responses. Using an individual social fear-conditioning (iSFC) paradigm, we examined social threat processing in adult male mice that were either group-housed (GH) or subjected to one week of social isolation (SI). While both groups avoided the threat-associated social stimulus (CS+) one day following iSFC, isolated mice displayed significantly more social investigation of both the CS+ and unreinforced CS− conspecifics. A screen of c-Fos and Arc expression across 47 brain regions in GH mice identified the nucleus accumbens (NAc) as a candidate region associated with social fear retrieval. We therefore used *in vivo* fiber photometry to record NAc population calcium dynamics across the iSFC paradigm, using GCaMP6f expressed under the CaMKIIα promoter. Calcium signals recorded from GH animals revealed a rapid and robust response upon CS+ investigation 30 minutes after iSFC. In SI animals, in contrast, this response was attenuated and did not significantly differ between CS+ and CS− interactions. Together, these findings demonstrate that one week of social isolation attenuates the NAc calcium response during early encounters with a threat-associated conspecific, alongside reduced expression of conditioned social avoidance.

## Introduction

Social behavior is intrinsically dynamic, requiring animals to flexibly adjust their interactions with conspecifics according to environmental and social contexts, as well as internal affective and physiological states^1,2^. Navigating complex social hierarchies demands an accurate perception of social signals and the appropriate appraisal of risk versus reward^2^. Deprivation of social interactions, such as during social isolation (SI), alters the individual’s internal state and can affect both social motivation and memory. Even brief periods of SI (acute SI) are sufficient to impair social recognition memory in adult rodents^3–5^. At the same time, acute SI can increase subsequent social investigation through neural mechanisms promoting the motivation for social contact^6^. Thus, the behavioral response to a previously encountered conspecific may depend on both memory of that individual and the general motivation to interact. How these influences shape responses to a conspecific associated with an aversive experience remains poorly understood.

In mice, social fear conditioning (SFC) paradigms pairing social investigation with a mild aversive stimulus reliably produce persistent social avoidance^7,8^. In the original SFC model, this avoidance was observed without accompanying changes in general anxiety, depressive-like behavior, or locomotion, providing a useful experimental approach to study social fear^7^. However, social investigation following SFC reflects the behavioral expression of the learned association and can also be influenced by the animal’s current motivational state. Individual social fear conditioning (iSFC) has been used by us and others as a model for individual-specific social fear in mice, in which investigation of a given conspecific is paired with foot shock and later reduces social investigation of this specific individual, but not of other individuals^9,10^. Examining responses to both threat-associated and unreinforced (safety-associated) social stimuli therefore provides an opportunity to assess how SI alters conditioned avoidance in relation to broader changes in social investigation.

Social threat processing involves distributed neural circuits that regulate the acquisition and expression of conditioned avoidance. Recent studies have implicated the prelimbic area of the medial prefrontal cortex (mPFC) in the development of lasting social avoidance and the mPFC–lateral habenula pathway in social fear expression^8,11^. Within these broader networks, the nucleus accumbens (NAc) is of particular interest because of its involvement in motivated social behavior^12,13^. Although the NAc has classically been framed as a hub for reward, recent studies show that accumbal dopamine signals carry information about social motivation, familiarity, and encounter outcome, while NAc neuronal populations also respond to aversive events^15,17,19^. These findings suggest that the NAc may contribute to the integration of social incentive and threat-related information during encounters with conspecifics.

SI further alters accumbal circuitry involved in social behavior. Following 24 hours of isolation, dopamine-related adaptations in a dorsal raphe–NAc shell circuit contribute to increased sociability in male mice^21^. In contrast, eight weeks of post-weaning isolation disrupt familiarity-related activity in infralimbic prefrontal neurons projecting to the NAc shell and impair social recognition^23^. Although these manipulations differ in duration and developmental timing, they demonstrate that accumbal circuits are sensitive to prior social experience. However, how NAc population activity accompanies investigation of a conditioned social threat, and whether a brief period of isolation in adulthood alters these responses during recall, remain unclear.

To address these questions, we combined an iSFC paradigm with a screen of c-Fos and Arc expression across 47 brain regions and *in vivo* fiber photometry. We compared social investigation in group-housed (GH) adult male mice with that in mice subjected to acute (one week) SI. Following the identification of the NAc as a candidate region in the histological screen of GH mice, we recorded NAc population calcium dynamics using GCaMP6f expressed under the CaMKIIα promoter. By examining responses to the threat-associated conspecific (CS+) and a safety-associated conspecific (CS−) before conditioning and during early and late recall, we assessed how recent social isolation affects conditioned social investigation and the accumbal responses accompanying it.

## Results

### One week of social isolation increases post-conditioning social investigation while preserving CS+ avoidance in untethered mice

To evaluate conditioned social avoidance under different housing conditions, we subjected GH mice and mice isolated for seven days (SI mice) to our iSFC paradigm^24–26^. The experimental design comprised pre-conditioning (PC), conditioning, and two recall stages. During PC, subjects performed two sequential social preference (SP) tests, each presenting either the CS− (C57BL/6J mouse) or the CS+ (BALB/cJ mouse) alongside an object. During conditioning in a different spatial context, mice were exposed to the CS+ and an object and received mild foot shocks (0.4 mA, 750 ms, typically 2–3 shocks) upon investigating the CS+. Early recall (ER) and late recall (LR) tests repeated the PC tests with the same social stimuli 30 minutes and 24 hours after conditioning, respectively (Figure 1A).

**Figure 1.**
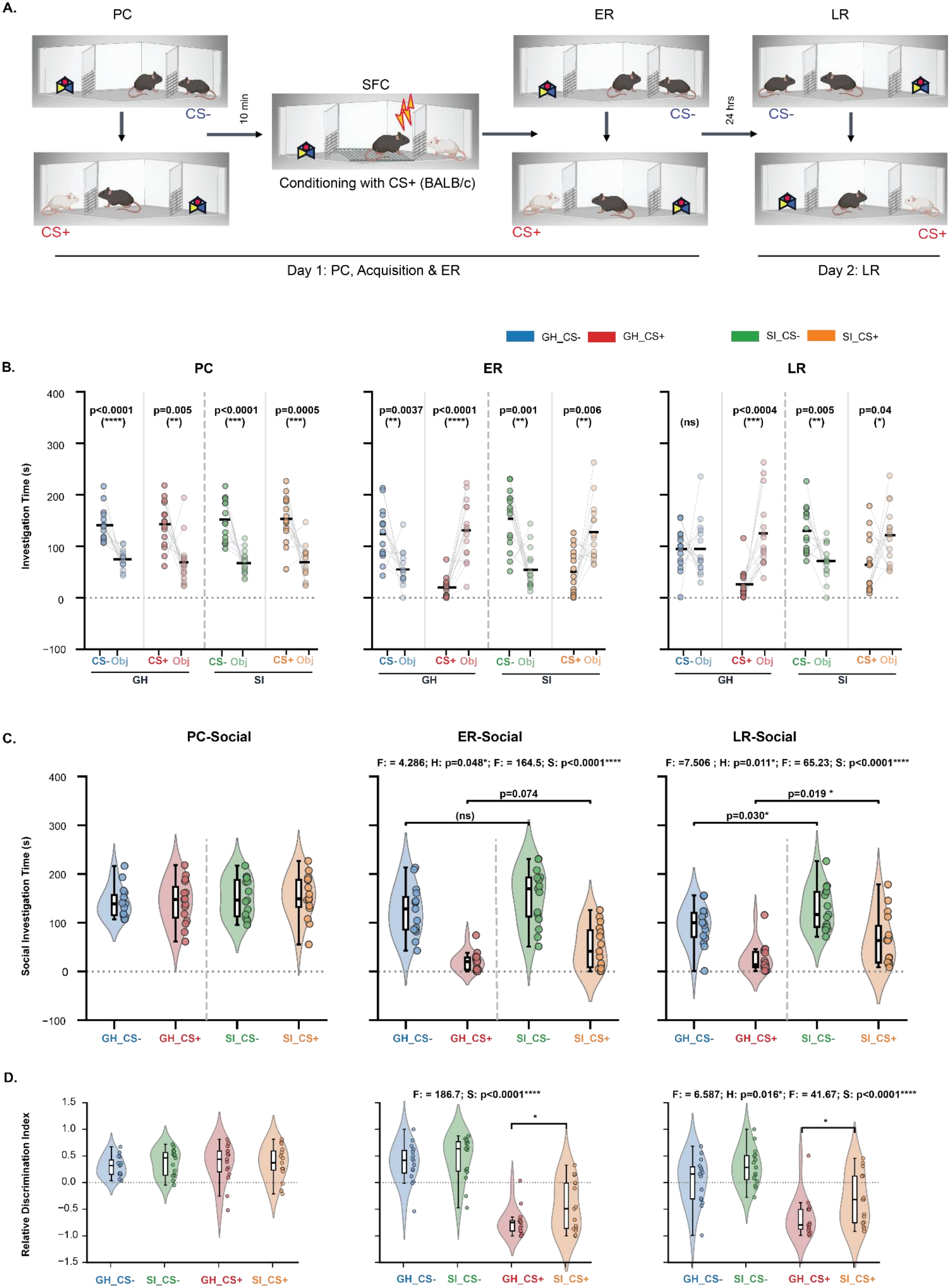
Social isolation increases social investigation after iSFC while preserving CS+ avoidance. **(A)** Timeline and experimental design of the iSFC paradigm, showing PC social preference (SP) tests, conditioning with the CS+, and ER and LR SP tests conducted 30 minutes and 24 hours after conditioning, respectively. **(B)** Social versus object investigation time. Within-subject comparisons of total investigation time directed toward the social stimulus (left, dark circles) and object (right, light circles) across PC, ER, and LR in GH and SI mice tested with CS− or CS+ (n = 15 mice per housing group). Horizontal black bars denote means, and gray lines connect paired observations from individual subjects. Comparisons used two-tailed paired t-tests or Wilcoxon signed-rank tests, as described in Methods. **(C)** Total social investigation time across PC, ER, and LR in GH and SI mice tested with CS− or CS+ (n = 15 mice per housing group). **(D)** Relative discrimination index (RDI) across PC, ER, and LR in GH and SI mice (n = 15 mice per housing group). RDI expresses preference for the social stimulus relative to the object within each test. Statistical annotations above panels C and D report two-way mixed-design repeated-measures ANOVA (TMR-ANOVA) results. Horizontal brackets denote pairwise comparisons using uncorrected Fisher’s LSD tests (see Methods). The processed data and statistical analyses are provided in Supplementary Table 1 (Sheets 1-2).

Within-subject comparisons during PC revealed a significant preference for the social stimulus over the object in both GH and SI mice, regardless of stimulus identity (CS+ or CS−; Figure 1B, left). A two-way mixed-design repeated-measures ANOVA (TMR-ANOVA) of social investigation time detected no significant main effects of housing or stimulus and no Housing × Stimulus interaction (Figure 1C, left). Analysis of the Relative discrimination index (RDI) likewise detected no significant main effects of housing or stimulus (Figure 1D, left). Thus, both housing groups exhibited social preference before conditioning, with no detected housing-dependent differences in these measures.

Additional analyses of PC sessions detected no significant differences in object investigation time or total distance traveled between GH and SI mice (Figure S1A–B, left). Thus, we found no evidence of baseline differences in object exploration or overall locomotion.

Following iSFC, both housing groups maintained a significant preference for the CS− over the object during ER, whereas they investigated the object more than the CS+, indicating conditioned avoidance of the CS+ (Figure 1B, middle). A TMR-ANOVA of social investigation detected significant main effects of housing and stimulus, without a significant interaction. *Post hoc* comparisons detected no significant housing difference in CS− investigation. While SI mice investigated the CS+ numerically more than GH mice, this comparison did not reach statistical significance (p = 0.074; Figure 1C, middle). Nevertheless, the RDI was significantly higher in SI than GH mice during CS+ tests, suggesting lower social avoidance, whereas no significant housing difference was detected during CS− tests (Figure 1D, middle).

During LR, a significant preference for the CS− over the object was detected in SI mice but not in GH mice. Both housing groups, nevertheless, continued to investigate the CS+ significantly less than the object (Figure 1B, right). A TMR-ANOVA of social investigation detected significant main effects of housing and stimulus, without a significant interaction. *Post hoc* comparisons showed that SI mice investigated both CS− and CS+ more than GH mice (Figure 1C, right). RDI analysis also detected significant main effects of housing and stimulus, with a higher RDI in SI than GH mice during CS+ tests, suggesting again lower social avoidance (Figure 1D, right). No significant differences in total distance traveled were detected during LR tests (Figure S1B, right).

Together, these findings show that untethered mice in both housing conditions retained CS+ avoidance following iSFC. Seven days of SI were associated with greater social investigation during late recall, extending to both the threat-associated and safety-associated conspecifics, and with a less negative social-versus-object RDI during CS+ recall tests. Overall, these results suggest reduced social avoidance following iSFC in SI animals.

### A screen of c-Fos and Arc expression after late iSFC recall identifies the NAc as a candidate region for further investigation

To identify candidate brain regions associated with social fear retrieval, we screened immediate-early gene (IEG) expression across 47 anatomically defined regions in GH mice after LR of iSFC. Automated quantification assessed expression of two molecular markers of neuronal activity, c-Fos and Arc (activity-regulated cytoskeleton-associated protein), in separate animal groups encountering either the CS− or the CS+ at LR. As expected, animals exposed to CS+ showed significantly less social investigation than animals exposed to CS− (Figure 2A). Representative NAc c-Fos images are shown in Figure 2B–C. Regional counts were normalized as described in Methods, and the 47 regions were ranked by the signed Z-score of the Mann–Whitney U comparison between CS+ and CS− groups (Figure S2A–B).

**Figure 2.**
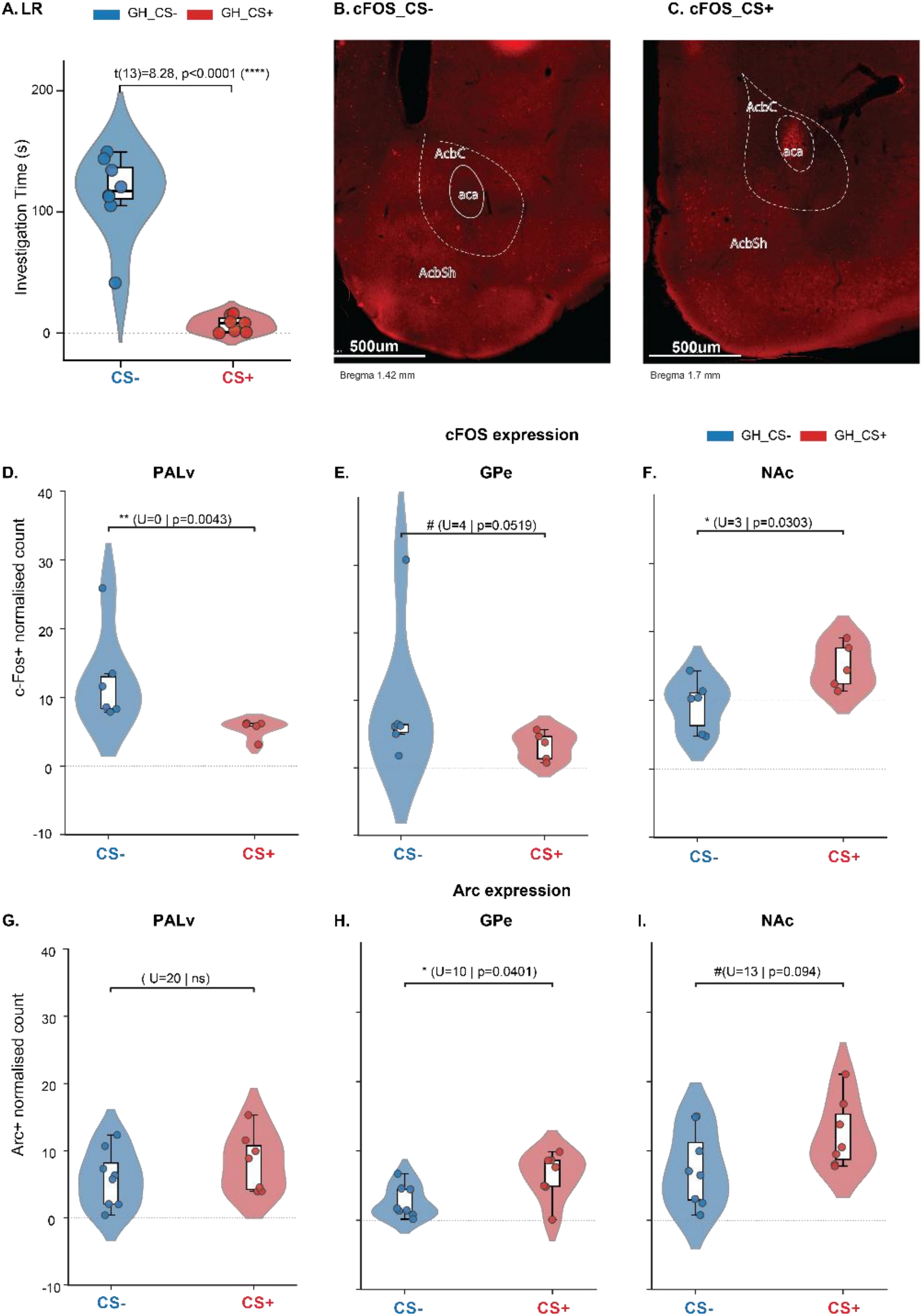
Regional c-Fos and Arc labeling after late iSFC recall identifies the NAc as a candidate for subsequent recordings. **(A)** Social investigation time during LR in animals (used both for c-Fos and Arc staining) presented with CS− (n = 8) or CS+ (n = 7). Groups were compared using an unpaired t-test with Welch’s correction. **(B)** Representative NAc c-Fos image following a CS− encounter during LR. **(C)** Representative NAc c-Fos image following a CS+ encounter during LR. **(D–I)** Normalized c-Fos (D–F) and Arc (G–I) counts in PALv, GPe, and NAc. Cohort sizes were n = 6 CS− and n = 5 CS+ for c-Fos, and n = 8 CS− and n = 7 CS+ for Arc. Brackets report Mann–Whitney U comparisons and nominal p-values. Normalization and statistical procedures are described in Methods. The processed data and statistical analyses are provided in Supplementary Table 1 (Sheets 3-4).

We used c-Fos labeling to prioritize candidate regions for subsequent recordings. At a nominal significance threshold of p < 0.05, the ventral pallidum (PALv) and NAc showed significant differences between CS+ and CS− groups. Normalized c-Fos counts were higher following CS+ exposure in the NAc (p = 0.0303) and lower in PALv (p = 0.0043; Figure 2D, F). The external segment of the globus pallidus (GPe) showed numerically lower c-Fos counts after CS+ exposure, but the comparison did not reach statistical significance (p = 0.0519; Figure 2E). For Arc, normalized counts were higher in the CS+ group in GPe (p = 0.0401), whereas the NAc difference was in the same direction but was not significant (p = 0.094), and no significant difference was detected in PALv (Figure 2G–I). Notably, the NAc c-Fos difference occurred despite less social investigation in the CS+ group.

Based on this exploratory screen, the NAc was selected for subsequent *in vivo* fiber photometry recordings during iSFC.

### Social isolation alters social investigation and stimulus-presentation responses in the nucleus accumbens

Following the identification of the NAc as a candidate region associated with social fear retrieval, we expressed GCaMP6f under the CaMKIIα promoter using AAV viral vector injections to the Nac and used fiber photometry to record population calcium signals during SP tests across the iSFC paradigm (Figure 3A–C). Because tethering can influence movement and social behavior, we first examined the behavioral profile of the photometry cohort^27,28^.

**Figure 3.**
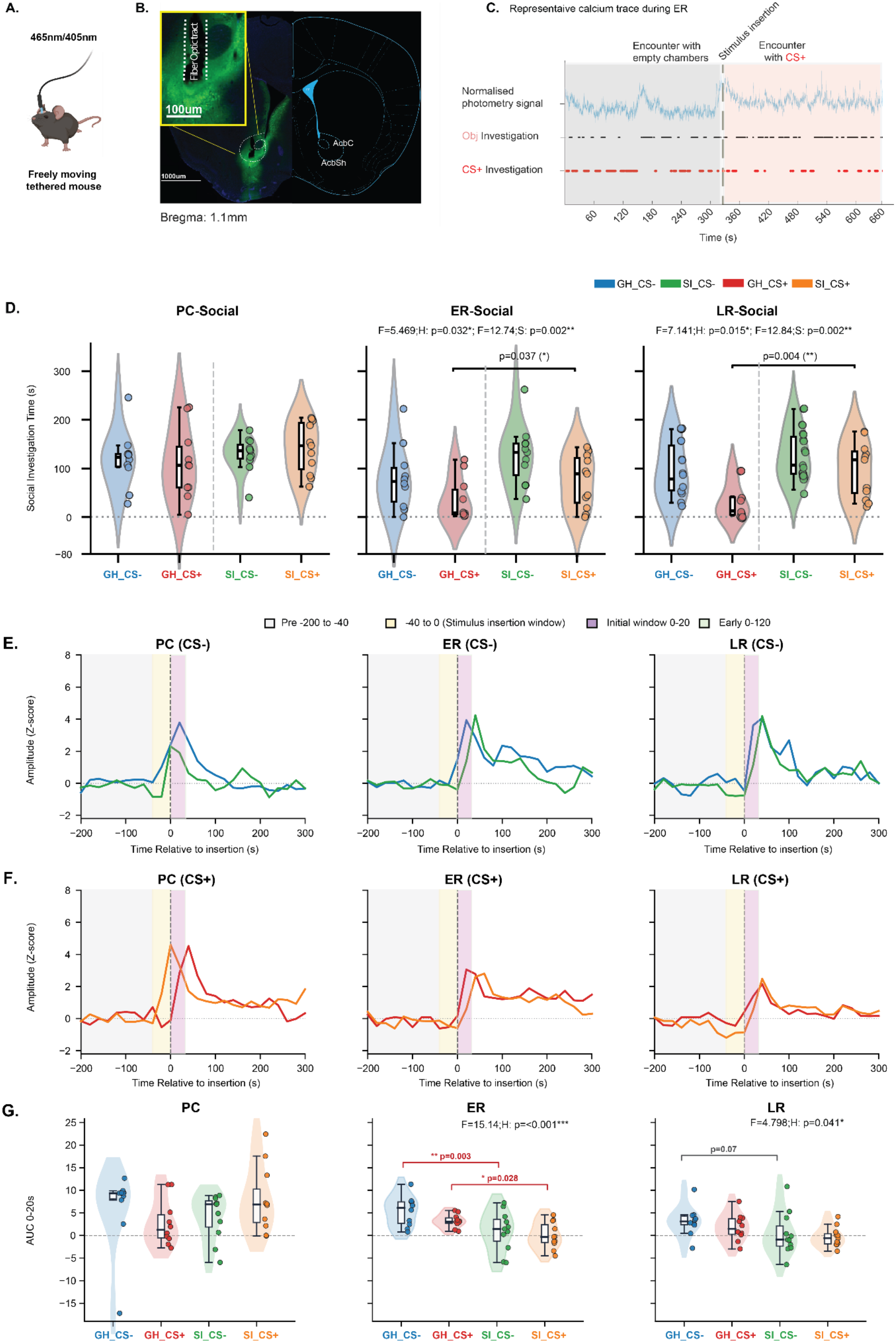
Social investigation and NAc calcium responses to stimulus presentation across the iSFC paradigm. **(A)** A scheme of a (tethered) freely moving mouse connected to the optical patch cord through an implanted fiber. **(B)** Histological verification of viral expression and fiber placement in the NAc. A representative coronal section (bregma +1.1 mm) shows GCaMP6f expression (green) alongside an atlas schematic. The inset shows the fiber tract. **(C)** Representative calcium trace during an ER CS+ test (10-Hz sampling, blue). Lower traces show behavioral event annotations for object (black) and CS+ (red) investigation, aligned with the calcium recording in the grey shaded area (empty chambers without social stimulus) and orange shaded area (chambers with social stimulus). **(D)** Total social investigation time across PC, ER, and LR in GH and SI sessions with CS− or CS+ conspecifics (GH, n = 10; SI, n = 11). **(E–F)** Mean normalized NAc calcium traces (z-scores, 20-s bins) during interaction with CS− (E; GH, blue; SI, green) or CS+ (F; GH, red; SI, orange) conspecifics across PC, ER, and LR. Cohort sizes were GH, n = 10, and SI, n = 11. The dashed line at t = 0 s marks the start of the encounter period. Shading denotes the pre-encounter period before insertion (−200 to −40 s, gray), preparation for stimulus insertion (−40 to 0 s, yellow shade) and initial response window (0 to 20 s, purple shade). **(G)** Initial calcium response, quantified as the AUC of the normalized signal over 0–20 s after encounter onset, across PC, ER, and LR. GH: blue, CS−; red, CS+. SI: green, CS−; orange, CS+ (Initial window, 0 to 20 s, purple). Statistical annotations above panels D and G report TMR-ANOVA results. Horizontal brackets denote pairwise comparisons using uncorrected Fisher’s LSD tests (see Methods). The processed data and statistical analyses are provided in Table S1 (Sheets 5-6).

During PC, a significant preference for the social stimulus over the object was detected only in SI mice presented with CS− (Figure S3A, left). A TMR-ANOVA of social investigation time detected no significant main effects of housing or stimulus and no interaction (Figure 3D, left). No significant group differences were detected in object investigation, RDI, or total distance traveled during PC (Figure S3B–D, left).

During ER, GH mice investigated the CS+ significantly less than the object, whereas this within-subject difference was not significant in SI mice (Figure S3A, middle). A TMR-ANOVA of social investigation detected significant main effects of housing and stimulus, without a significant interaction. *Post hoc* comparisons showed less CS+ investigation in GH than SI mice (Figure 3D, middle). RDI analysis detected a significant main effect of stimulus, and a *post hoc* comparison showed lower CS+ RDI values in GH than SI mice (Figure S3C, middle).

During LR, GH mice continued to investigate the CS+ significantly less than the object, whereas no significant difference was detected in SI mice. A significant preference for the CS− over the object was detected in SI mice but not in GH mice (Figure S3A, right). A TMR-ANOVA of social investigation detected significant main effects of housing and stimulus, and *post hoc* comparisons showed greater CS+ investigation in SI than GH mice (Figure 3D, right). RDI analysis likewise detected significant main effects of housing and stimulus, with higher CS+ RDI values in SI than GH mice (Figure S3C, right). Changes in object exploration were also observed during LR (Figure S3B, right), whereas no significant differences in total distance traveled were detected (Figure S3D, right).

Thus, the fiber photometry (tethered) cohort showed a housing-dependent difference in CS+ investigation in the same direction as the untethered cohort. However, the within-subject preference profiles differed between cohorts: social-over-object preference before conditioning was less consistently detected in tethered mice, and significant CS+ avoidance relative to the object during recall was detected only in the GH photometry group.

We next analyzed NAc population calcium dynamics in GH (n = 10) and SI (n = 11) cohorts across PC, ER, and LR sessions. Traces (sampled at 10 Hz) were examined over a 500-s window spanning the pre-encounter period (−200 to 0 s) and the 300-s encounter period (0 to 300 s), using 20-s bins (Figure 3E–F). We consider the 40 seconds before actual stimulus insertion (time 0) as a preparation period, where the animals may respond to the preparations made by the experimenter before stimulus insertion (yellow bars in Figure 4E-F). Therefore, we did not include this period in our calculations.

**Figure 4.**
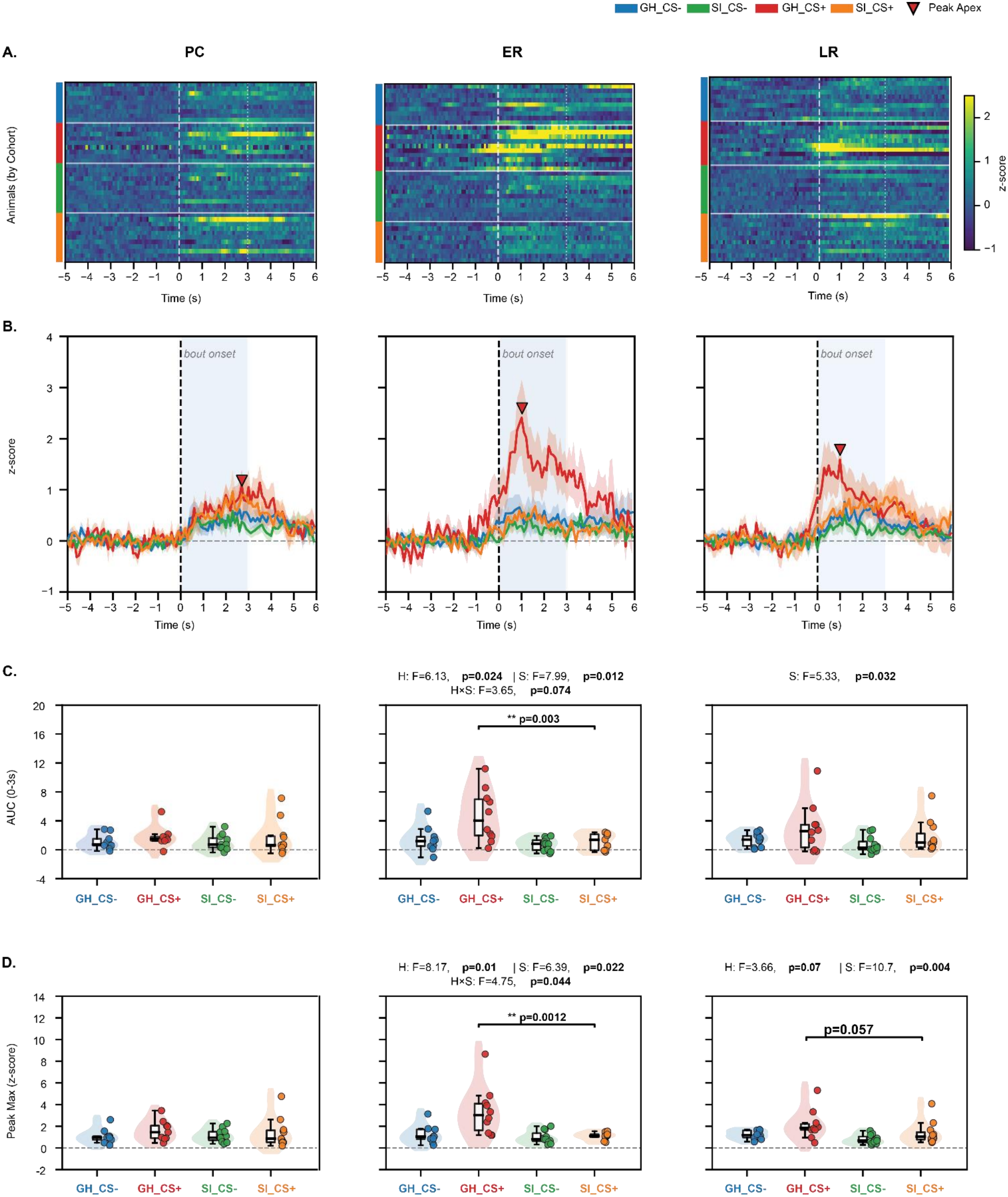
NAc population calcium responses aligned to social investigation onset across the iSFC paradigm. **(A)** Heatmaps of normalized calcium traces (z-scores, 0.1-s bins) for individual subjects, grouped as GH CS−, GH CS+, SI CS−, and SI CS+, from −5 to +6 s relative to investigation onset (dashed line, t = 0 s) during PC, ER, and LR. Cohort sizes were GH, n = 10, and SI, n = 11; session-specific inclusion followed the criteria described in Methods. **(B)** Mean ± SEM traces of normalized calcium activity. The light-blue shading indicates the 0–3-s post-onset window used for the analyses in C and D. Downward dark-red triangles mark peaks of the GH CS+ mean trace. **(C)** AUC of the normalized calcium signal during the 0–3-s time window after social investigation onset in PC, ER, and LR. **(D)** Maximum normalized calcium amplitude within the 0–3-s time window after social investigation onset in PC, ER, and LR. Statistical annotations above panels C and D report TMR-ANOVA results. Horizontal brackets denote pairwise comparisons using uncorrected Fisher’s LSD tests (see Methods). The processed data and statistical analyses are provided in Supplementary Table 1 (Sheets 7-8).

During the pre-encounter period before stimulus insertion (−200 to −40 s), mean normalized signals remained close to zero in both housing groups during CS− and CS+ tests. In contrast, stimulus presentation was accompanied by transient initial increases in NAc calcium signals during the early encounter period across all sessions (Figure 3E–F). We quantified the initial response as the area under the curve (AUC) over 0–20 s. During PC, a TMR-ANOVA detected no significant main effects of housing or stimulus (Figure 3G, left). During ER, the same analysis detected a significant main effect of housing, without a significant stimulus effect or interaction. *Post hoc* comparisons showed lower initial responses in SI than GH mice during both CS− and CS+ tests (Figure 3G, middle). An additional three-way repeated-measures ANOVA detected a main effect of session (p = 0.002) and interaction between housing and session (p = 0.047) (Table S1, Sheet 5).

During LR, analysis of the initial 0–20-s AUC detected a significant main effect of housing, without a significant main effect of stimulus or interaction (Figure 3G, right). A *post hoc* housing comparison during CS− tests was only borderline significant (p = 0.070).

Together, these analyses show lower stimulus-presentation responses in SI mice, with significant housing differences during both CS− and CS+ tests at ER and a trend toward similar differences at LR. No significant effect of stimulus was detected for this initial response.

### Social isolation attenuates CS+ investigation-associated NAc calcium responses during early recall

To examine calcium responses associated with individual investigation bouts, we aligned the NAc calcium signals to the onset of social investigation bouts and quantified the AUC and peak amplitude within the following 0–3 s time window (Figure 4A–D). During PC, bouts were accompanied by relatively small calcium transients, with no significant differences detected in AUC or peak amplitude across housing and stimulus conditions (Figure 4C–D, left).

Following iSFC, the ER session revealed a pronounced calcium response at the onset of CS+ investigation in GH mice, peaking within approximately 1–2 s of contact. Responses during GH CS− investigation and SI CS+ investigation were much smaller (Figure 4A–B, middle). A TMR-ANOVA of the AUC across the 0–3-s time window detected significant main effects of housing and stimulus, while the interaction did not reach statistical significance (p = 0.074). *Post hoc* comparison confirmed a larger CS+ response in GH than SI mice (p = 0.003; Figure 4C, middle). Peak-amplitude analysis detected significant main effects of housing and stimulus and a significant Housing × Stimulus interaction (p = 0.044). The CS+ peak was higher in GH than SI mice (p = 0.0012; Figure 4D, middle).

During LR, the mean GH CS+ calcium transient was descriptively smaller than at ER (Figure 4A–B, right). Analysis of the 0–3-s AUC detected a significant main effect of stimulus, without a significant main effect of housing or interaction (Figure 4C, right). Peak-amplitude analysis also detected a significant main effect of stimulus, whereas the housing effect did not reach statistical significance (p = 0.070). The *post hoc* GH-versus-SI comparison for CS+ peak amplitude was also only borderline significant (p = 0.057; Figure 4D, right). Thus, the LR analyses did not establish a clear and significant between-housing difference in CS+ bout-linked responses, as observed during ER.

We also aligned calcium signals to object investigation bouts across PC, ER, and LR. Object-directed bouts were accompanied by relatively small calcium responses in both housing groups (Figure S4A–D), without the pronounced mean response observed during GH CS+ social investigation at ER.

Together, these findings show that early iSFC recall in GH mice is accompanied by a prominent NAc population calcium response during CS+ investigation. This response was markedly attenuated after seven days of SI. The neural difference was accompanied by greater CS+ investigation in the SI photometry cohort, linking recent housing conditions to both conditioned social investigation and the calcium responses associated with it.

## Discussion

In the present study, we combined an individual social fear conditioning (iSFC) paradigm with a screen of immediate-early gene expression and *in vivo* fiber photometry to examine how one week of social isolation affects social investigation of the conditioned stimulus and the associated NAc population calcium dynamics. Untethered mice in both housing conditions retained avoidance of the threat-associated conspecific, while SI mice showed greater social investigation during late recall and a less negative social-versus-object discrimination index during CS+ recall tests. Following the identification of the NAc as a candidate region in the histological screen, photometry revealed a prominent calcium response at the onset of CS+ investigation, specifically during early recall in GH mice. This response was strongly attenuated in SI mice, which also investigated the CS+ more. These findings suggest that recent social experience influences both the expression of conditioned social avoidance and the accumbal response accompanying encounters with a threat-associated individual.

The use of iSFC is relevant to the interpretation of these findings. Whereas the original SFC model produces avoidance that extends to unfamiliar conspecifics^7^, iSFC examines responses to previously encountered individuals with different conditioning histories^9,24^. Kassraian et al. (2024) showed that dorsal hippocampal CA2 activity is required for discrimination between threat-associated and safety-associated conspecifics; inhibiting this region during encoding or recall produced fear responses to both individuals. In our study, untethered SI animals continued to approach the CS− and retained CS+ avoidance. Thus, the behavioral pattern does not resemble a generalized spread of avoidance across conspecifics. It instead raises the question of how prior social experience on one hand and social need on the other hand, change the balance between investigation and avoidance when a familiar individual has acquired aversive significance.

One possible contribution is an increased motivation for social contact following isolation. Matthews et al. (2016) showed that dorsal raphe dopamine neurons contribute to the increase in sociability following acute isolation. Choi et al. (2022) further identified a dorsal raphe–NAc shell circuit, involving D1 receptor-expressing accumbal neurons, that promotes increased sociability after 24 hours of isolation in male mice. Our observation that SI mice investigated both CS+ and CS− more than GH mice during late recall is compatible with a broader change in social motivation. Nevertheless, we did not detect a housing difference in social investigation before conditioning, and the behavioral measures used here do not directly quantify the motivation to obtain social contact. Thus, increased social drive remains a plausible explanation for part of the phenotype, rather than a mechanism demonstrated by the present experiments.

Changes in social memory may also contribute. Acute isolation has been shown to impair social recognition memory in adult rats^29^, while work in mice has implicated enhanced Rac1-dependent forgetting following isolation^5^. However, recognition of a familiar conspecific and avoidance of a threat-associated individual are related but distinct behavioral outcomes. The persistence of CS+ avoidance in our untethered SI mice indicates that isolation did not eliminate the behavioral expression of the learned association. Moreover, the increase in late-recall investigation extended to the CS−, with no significant Housing × Stimulus interaction for investigation time. The current findings, therefore, do not establish a selective failure of social fear memory consolidation.

The regional IEG screen provided a basis for examining the NAc during these encounters. Normalized c-Fos labeling was higher following CS+ than CS− exposure despite lower social investigation in the CS+ group, suggesting that the labeling difference was not simply proportional to the duration of social contact. However, the screen was exploratory: comparisons across 47 regions were evaluated at nominal significance thresholds, the NAc Arc difference did not reach significance, and the experiment included GH animals only. The results identify the NAc as a candidate associated with the conditioned encounter, without establishing that it is uniquely involved in social threat retrieval or that isolation alters its IEG response.

Our findings are consistent with a role for the NAc in processing social experiences with different motivational and aversive properties. Gunaydin et al. (2014) demonstrated that activity in the VTA–NAc projection accompanies and can regulate social interaction^30^. Dai et al. (2022) subsequently showed that NAc core dopamine signals carry information about social motivation, familiarity, and the outcome of an interaction, while Dinckol et al. (2023) identified accumbal neuronal ensembles responding to experienced and observed aversive events. In Syrian hamsters, Cross et al. (2025) reported distinct dopamine responses in the NAc core and shell during rewarding and aversive social encounters. Together, these studies provide a framework in which accumbal activity depends on the significance and behavioral context of an encounter. The CS+ investigation response observed here extends this framework to encounters with a previously conditioned social stimulus. However, our recordings measured calcium signals in neurons expressing GCaMP6f under the CaMKIIα promoter, rather than dopamine release, and cannot by themselves identify a dopamine-mediated mechanism.

The temporal alignment of the recordings further distinguishes two aspects of the NAc response. Initial responses to stimulus presentation were lower in SI than GH mice during early recall for both CS+ and CS− tests. In contrast, alignment to individual investigation bouts revealed a pronounced GH CS+ response during the first seconds of contact, with much lower responses in SI mice. The significant Housing × Stimulus interaction for peak amplitude supports a stimulus-dependent housing effect on this measure, although the interaction for the 0–3-s AUC did not reach significance. This distinction suggests that isolation may affect both the response to the onset of a social encounter and the rapid response accompanying investigation of the threat-associated individual.

An attenuated CS+ response could reflect reduced recruitment of processes contributing to threat evaluation or avoidance, potentially allowing investigation to proceed despite the previous aversive association. This interpretation is consistent with the greater CS+ investigation in the SI photometry cohort, but other explanations remain possible, including differences in attention, arousal, or the sensory and motor features of investigation. Related work shows that social isolation can alter accumbal circuits supporting social behavior: eight weeks of post-weaning isolation disrupt familiarity-related activity in infralimbic neurons projecting to the NAc shell and impair social recognition^23^. That developmental manipulation differs substantially from seven days of isolation in adulthood, and the increased sociability described after 24-hour isolation by Choi et al. (2022) involves a different circuit and behavioral setting. These comparisons emphasize that isolation-related changes depend on the neuronal population, duration of isolation, and social experience being tested.

Together, our findings show that seven days of social isolation alter conditioned social investigation and attenuate the NAc population calcium response accompanying CS+ investigation during early iSFC recall.

The persistence of CS+ avoidance in untethered SI mice indicates that reduced avoidance can coexist with retained expression of the learned association. The NAc response provides a candidate neural correlate of how recent social experience influences encounters with a threat-associated individual. Establishing its contribution to behavior will require experiments that distinguish changes in social motivation, memory, and the expression of avoidance.

## Limitations

Several limitations should be considered. First, the behavioral profiles of the untethered and photometry cohorts were not identical. Although both cohorts showed greater CS+ investigation in SI animals in at least some recall comparisons, social preference before conditioning was less consistently detected in the tethered cohort, and significant CS+ avoidance relative to the object was detected only in its GH group. Surgery, tethering and handling differences could contribute to these profiles, but their individual effects were not tested. The photometry findings should therefore be interpreted in relation to the behavior of the recorded animals.

Second, bulk photometry does not resolve individual neurons or identify the cellular source of the signal. Work in striatum has shown that photometry can be dominated by nonsomatic calcium changes and need not closely track population spiking^31^. Accordingly, the rapid transient reported here should not be equated with a synchronized firing burst. Expression under the CaMKIIα promoter also does not, by itself, establish restriction to a particular D1- or D2-expressing population. Moreover, these receptor-defined populations do not map simply onto direct and indirect pathways in the NAc^32^. Quantifying viral expression across cell types, resolving core and shell contributions, and combining cell-resolved imaging with targeted recordings would help identify the populations underlying the response. Such experiments would also clarify whether isolation changes the recruitment of particular ensembles or the calcium dynamics of a broader population.

Finally, the study was limited to adult male mice and one isolation duration. The sex-dependent effects of isolation reported by Choi et al. (2022) highlight the need to examine females and to vary the duration and timing of social deprivation before generalizing the present findings.

Future work should place the NAc response within the broader circuitry supporting conditioned social behavior. In addition to the role of hippocampal CA2 in discriminating social threat from safety^9^, the prelimbic cortex contributes to the development of lasting social avoidance^8^, and inhibition of the mPFC– lateral habenula projection reduces social fear expression^11^. These findings indicate that distinct components of social threat learning and expression can be investigated within defined circuits. Projection-specific recordings and causal manipulations could determine how information about a conspecific’s identity and conditioning history reaches the NAc, and how recent isolation changes its influence on behavior. In particular, this approach could test whether the attenuated calcium response contributes to reduced avoidance or accompanies a shift in social investigation generated elsewhere in the network.

## Methods

### Key resources table

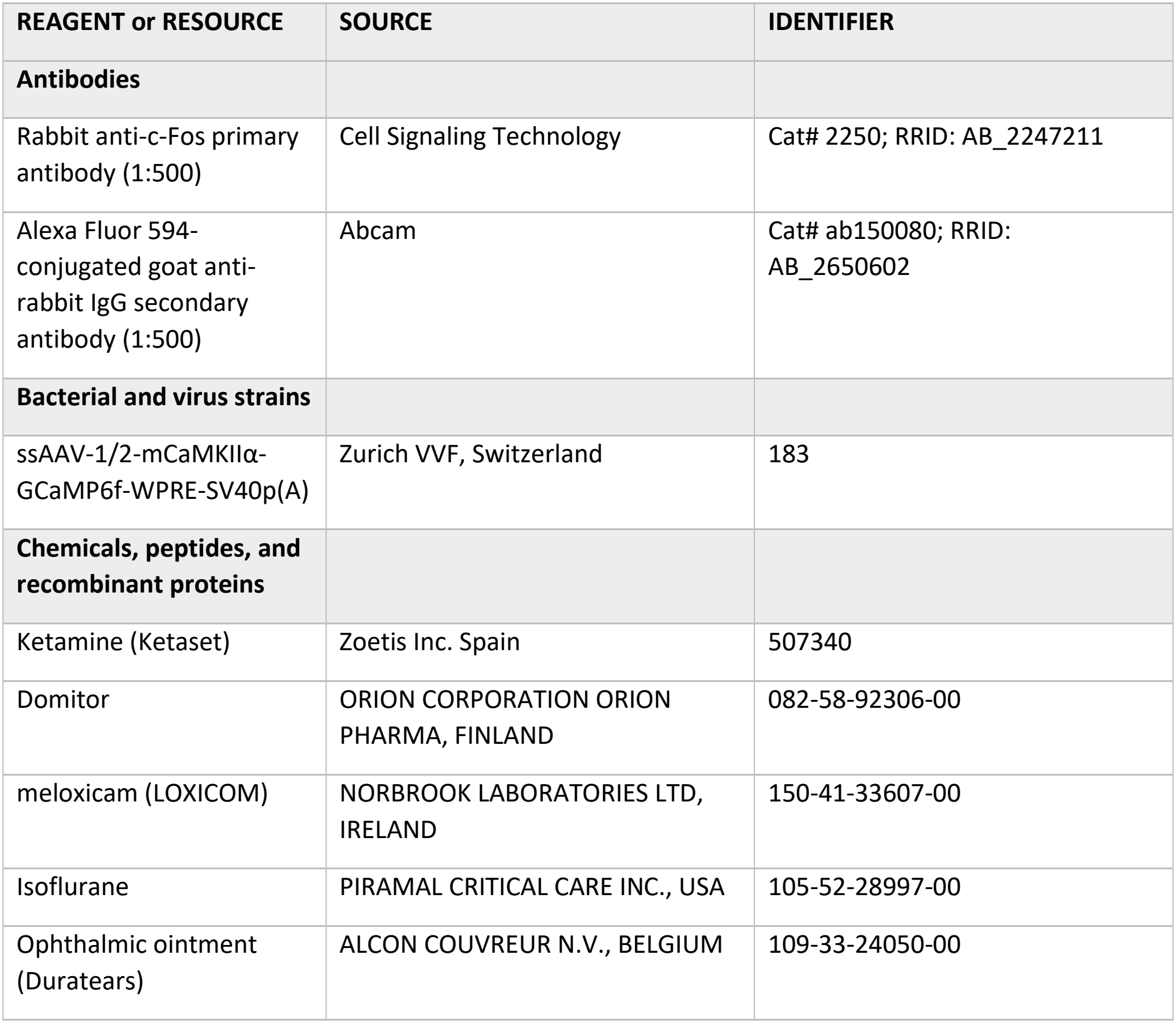
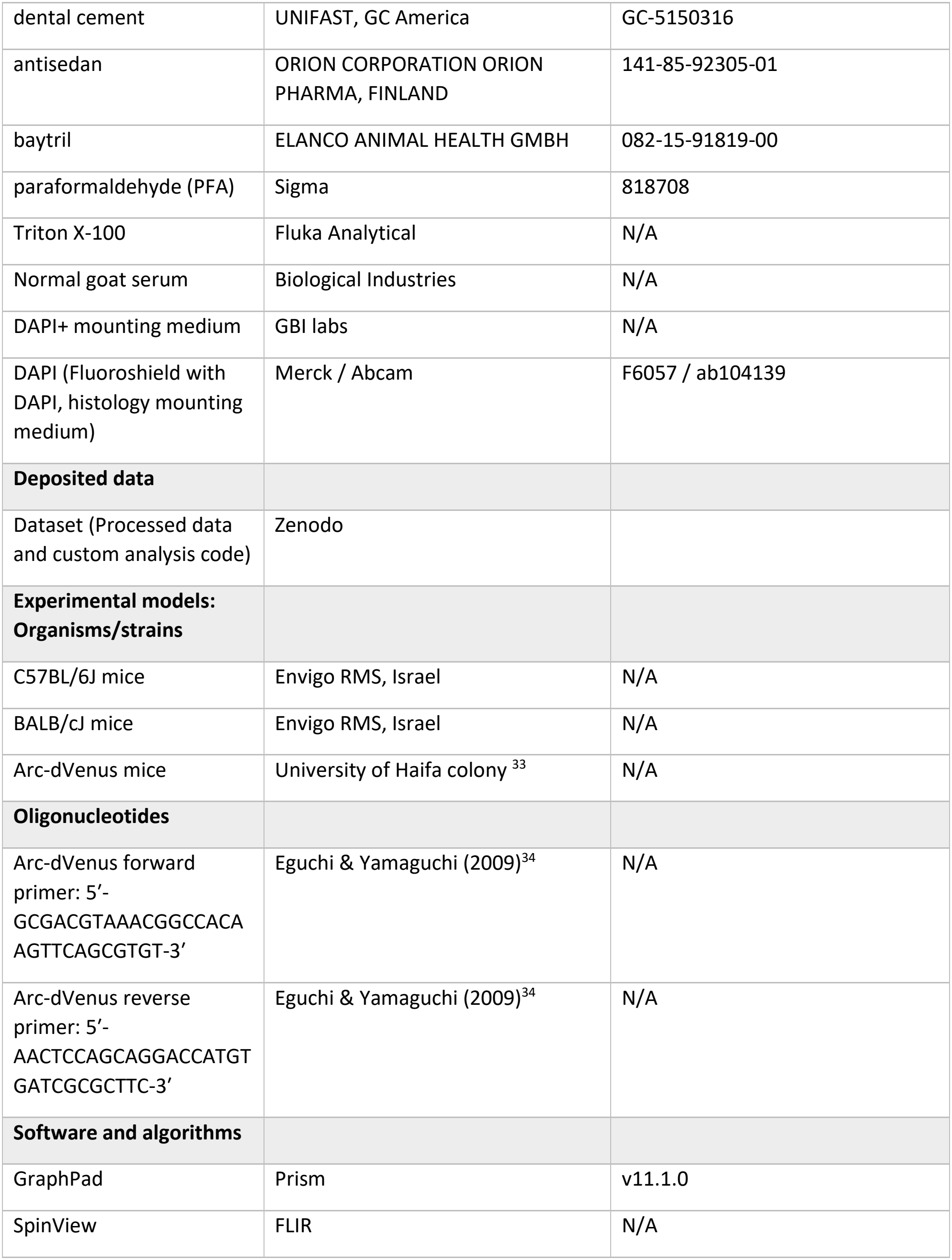
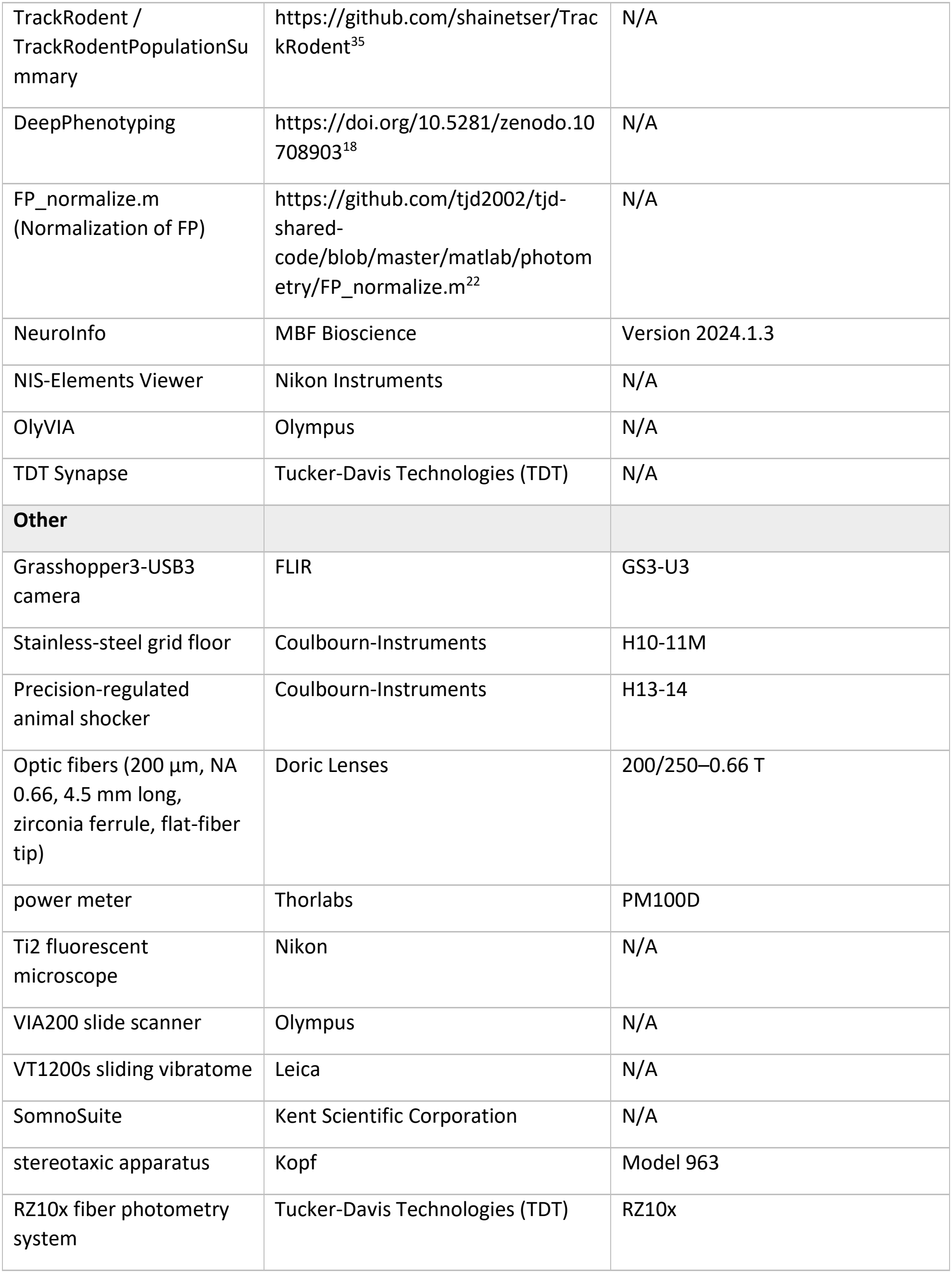
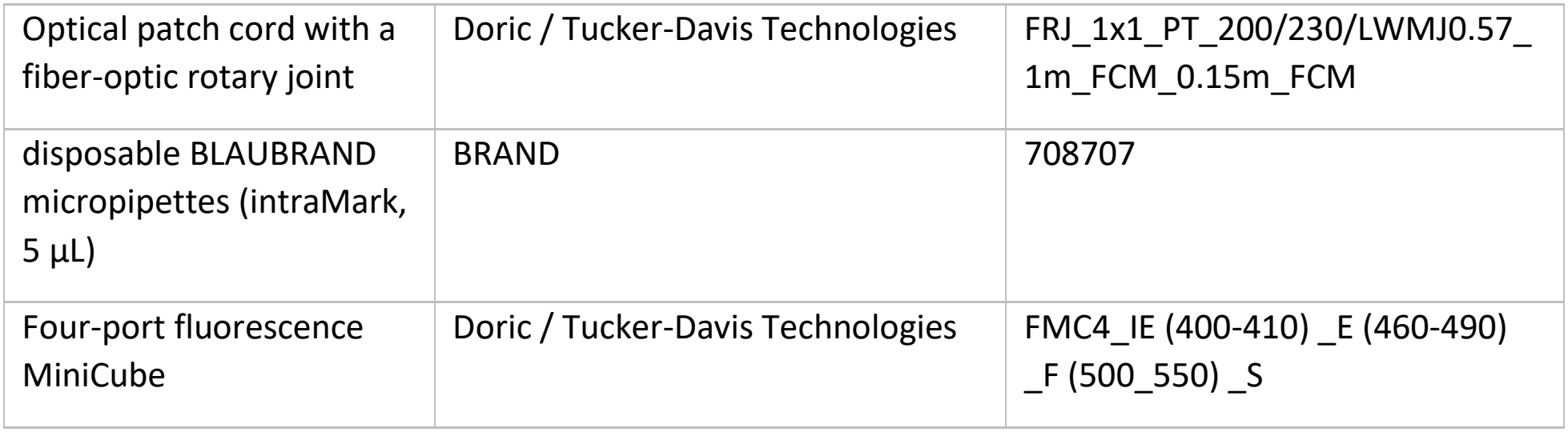

#### 1. Animals

Adult C57BL/6J male mice (≥10 weeks old) were commercially obtained from Envigo, Israel, and were used as either subjects or stimuli. Adult BALB/cJ males (age-matched, 10-18 weeks old, Envigo, Israel) were used as CS+ stimuli for the iSFC paradigm. The Arc-dVenus mice^33^ were derived from a colony of mice raised at the University of Haifa. All subject animals were GH (2-5 per cage) under standard conditions when obtained from Envigo. After at least one week of acclimation, C57BL/6J subjects were randomly assigned to either continue group housing or undergo seven days of SI. Mice were maintained under a 12 h light/dark cycle (lights on at 9 PM), with food and water available *ad libitum*. Mice were habituated to the experimental suite for around 30 minutes before the assay. All procedures were approved by the institutional animal care and use committee of the University of Haifa and conducted in accordance with the National Institutes of Health Guidelines.

##### *Arc-dVenus* mouse genotyping

For genotyping, genomic DNA was isolated from ear punch biopsies. The *Arc-dVenus* allele was amplified using primers specific to the *dVenus* coding sequence (forward, 5′-GCGACGTAAACGGCCACAAGTTCAGCGTGT-3′; reverse, 5′-AACTCCAGCAGGACCATGTGATCGCGCTTC-3′), yielding a ∼610-bp product as previously described^34^. Colony propagation was carried out by intercrossing heterozygous mice with C57BL/6J mice, and PCR-confirmed heterozygous individuals were used for all experimental cohorts.

#### 2. Behavior

##### Apparatus

As previously described ^14,16,18^, tests were conducted in a white Plexiglas arena (37 × 22 × 35 cm) (Figure 1A) placed in the middle of an acoustically dampened chamber (60 × 65 × 80 cm) with uniform illumination (red LED strips). Two triangular Plexiglas chambers (12 cm isosceles, 35 cm height) were placed randomly in two opposite corners of the arena to hold the animal or object (plastic toy) stimulus. A metal mesh (12 × 6 cm, 1 × 1 cm holes) placed at the bottom end of the triangular chambers enabled direct interaction between the subject animal and the stimulus. A high-quality monochromatic camera (Grasshopper3-USB3, FLIR) equipped with a wide-angle lens was placed at the top of the acoustic chamber and connected to a computer, enabling a clear view and recording (∼30 fps) of the subject behavior using commercial software (SpinView, FLIR). The apparatus was cleaned with 10% ethanol (v/v) before initial use and between consecutive SP trials to minimize residual odor cues.

##### Individual social fear conditioning (iSFC) paradigm

The iSFC paradigm comprised PC, conditioning, ER, and LR sessions and assessed responses to a safety-associated (CS−) and a threat-associated (CS+) conspecific.

**Habituation and PC.** On day 1, subjects were first habituated to the arena with two empty chambers for 15 minutes, followed by two consecutive social preference (SP) tests. The first PC social preference test included three consecutive 5-minute phases: (1) a pre-encounter phase with empty chambers, (2) an encounter phase with the first social stimulus (C57BL/6J, CS−) alongside a nonsocial stimulus (plastic toy), and (3) a post-encounter phase with empty chambers. Following an additional 10-minute habituation period, the second social preference test was conducted in a similar manner, except that a BALB/cJ mouse (CS+) served as the social stimulus during the encounter phase. We altered the arrangement of the triangular stimulus chambers between the two SP tests to control for spatial memory effects.

**iSFC session.** 10 minutes after the PC stage, subjects were placed in the iSFC arena and habituated for 15 minutes. Immediately following habituation, a 5-min iSFC session was conducted. The arena was equipped with a stainless-steel grid floor (H10-11M, Coulbourn-Instruments) connected to a shock generator (precision-regulated animal shocker H13-14, Coulbourn-Instruments), customized to enable manual delivery of unconditioned foot shocks. The BALB/cJ strain served as the CS+ stimulus and was paired with mild foot shock each time the subject initiated an investigation bout towards it (0.4 mA, 750 ms shocks, typically 2–3 shocks). Following conditioning, subjects were moved to fresh cages and kept individually for 30 minutes. Following the ER session, the GH and SI animals were returned to their pre-testing housing cages.

**Recall tests.** ER SP tests were conducted 30 minutes after the iSFC session, and LR tests were conducted 24 h after conditioning. For both recall sessions, the same two individual social stimuli (CS− and CS+) used during PC were presented in the original PC Plexiglas testing arena. Each test included pre-encounter, encounter, and post-encounter phases, as in PC.

#### 3. c-Fos and Arc immunostaining and visualization

**Behavioral testing.** To identify brain regions associated with social fear retrieval, we employed a modified iSFC paradigm. GH subjects individually performed the PC, conditioning, and ER sessions as described above. During LR, subjects performed the SP test with either the CS− stimulus (c-Fos: n = 6; Arc: n = 8) or the CS+ stimulus (c-Fos: n = 5; Arc: n = 7). The animals were then returned to their home-cage and sacrificed 4 hours later.

**Tissue Preprocessing and Sectioning.** Mice underwent transcardial perfusion 4 h after LR using 100–200 mL of 0.1 M phosphate-buffered saline (PBS) (pH = 7.4), followed by fixation with approximately 100 mL of 4% paraformaldehyde (PFA, Sigma) in PBS. Extracted brains were stored in 4% PFA until 50-µm-thick coronal sections were cut using a Leica VT1200s vibratome.

**Immunostaining.** Free-floating brain slices were washed in PBS (3 × 10 min) and treated with a blocking solution of 0.3% Triton X-100 (Fluka Analytical) and 5% normal goat serum (Biological Industries) in PBS for 2 hours at room temperature. Sections were probed overnight at 4 °C on a shaker with a rabbit anti-c-Fos primary antibody (1:500; Cell Signaling Technology). Following washing (3 × 10 min in PBS), slices were incubated with an Alexa Fluor 594-conjugated goat anti-rabbit IgG secondary antibody (1:500, Abcam) for 2 h at 4 °C. After a final PBS wash (3 × 10 min) at room temperature, slices were mounted on slides, air-dried, and coverslipped with DAPI+ mounting medium (GBI labs).

#### 4. Microscopy

Brain sections were imaged on a Nikon Ti2 fluorescence microscope using a 10× Nikon camera or a 20× Zyla camera objective. Excitation/emission filtering was configured with a blue filter set for DAPI and a FITC filter for Arc+ cells, while a Cy5 channel was used for c-Fos+ cells. Images were visualized using NIS-Elements Viewer software (Nikon Instruments).

To evaluate regional activity-associated labeling, we quantified c-Fos and Arc expression across 47 brain regions using NeuroInfo software (Version 2024.1.3, MBF Bioscience) with the sections co-registered to the Allen Mouse Brain Atlas. These 47 regions were selected on the basis of Arc labelling, which is most prominent in glutamatergic neurons and did not label thalamic regions. C-FOS gave a broader view of active brain areas

#### 5. Stereotaxic surgery for virus injection and fiber implantation

Mice were anesthetized with an intraperitoneal injection of a mixture of ketamine, Domitor, and the painkiller meloxicam (0.13 mg/g, 0.01 mg/g, and 0.01 mg/g, respectively). Anesthesia levels were periodically assessed by toe pinch reflexes and maintained using isoflurane (0.2%, SomnoSuite, Kent Scientific Corporation). Core body temperature was actively regulated at 37 °C using a custom closed-loop temperature controller connected to a temperature probe and a heating pad placed under the animal. To preserve eye moisture, ophthalmic ointment (Duratears; Alcon, Couvreur, NV) was applied. Once fixed in a stereotaxic apparatus (Kopf), the surgical area was shaved, disinfected, and incised to clear the underlying skull. The bregma and lambda were aligned to ensure a level head position. Left-sided coordinates were marked on the skull, and a small craniotomy was performed with a high-speed drill. 300 nL of ssAAV-1/2-mCaMKIIα-GCaMP6f-WPRE-SV40p(A) virus (Viral Vector Facility, University of Zurich, Switzerland) was injected into the NAc (AP, +1.42 mm; ML, −1.1 mm; DV, +4.5 mm). The virus was delivered by manual application using a 50 mL syringe connected to a pulled glass capillary through a plastic tube to apply air pressure (BRAND, disposable BLAUBRAND micropipettes, intraMark, 5 µl), as previously described ^20^. Following viral delivery, an optic fiber (Doric Lenses; 200 µm, 0.66 NA, 4.5 mm length, zirconia ferrule, flat fiber tip) was implanted into the NAc at the same AP and ML coordinates, with its tip positioned 200 µm dorsal to the injection site. The implanted fiber and anchoring skull screws were secured to the cranium using dental acrylic cement (UNIFAST, GC America). Anesthesia was reversed using a subcutaneous injection of Antisedan (0.1 mL/10 g body weight), and 3-day postoperative care included antibiotics (Baytril, 5%; 0.003 mL/10 g) and analgesia (meloxicam, 0.01 mg/g) to prevent infection and relieve pain. Following post-surgical recovery, mice were GH (2-3 per cage) for three weeks to facilitate robust viral expression. Before behavioral testing and fiber-photometry recordings, mice were randomly assigned to either remain GH or undergo seven days of SI.

#### 6. Fiber photometry recordings

Fiber photometry recordings were performed using the behavioral apparatus described above. Under brief isoflurane anesthesia (∼10 s), animals were connected to the optical fiber of the recording system through a sleeve connector (Doric). Following the attachment, subjects were given a 15-minute habituation period within the behavioral arena prior to the recording.

In vivo calcium signals were recorded using an RZ10x fiber photometry system (Tucker-Davis Technologies, TDT) coupled to a Doric optical assembly. The Doric optical path included 600 µm mono-fiber optic patch cable cords connected to a four-port fluorescence MiniCube (FMC4_IE (400-410) _E (460-490) _F (500_550) _S) for single-color recordings. Light was delivered to and collected from the animal via a 200 µm patch cord with a fiber-optic rotary joint (FRJ_1×1_PT_200/230/LWMJ0.57_1m_FCM_0.15m_FCM). Excitation light was sinusoidally modulated using TDT Synapse software at 330 Hz for the GCaMP6f signal channel (465 nm) and 210 Hz for the isosbestic control channel (405 nm). LED current was adjusted by a 5 mA offset to maintain the signal voltage between 0 and 200 mV, and raw signals were demodulated using a 6 Hz low-pass filter. Output power was maintained within the range of 11-18 µW for the 405 nm channel and 20-30 µW for the 465 nm channel. Light intensity levels for the 465-nm and 405-nm channels were verified by measuring output power with an external power meter (PM100D, Thorlabs) every 2-3 recording days. Behavior was captured at 30 fps via a camera (Grasshopper3 USB3, FLIR) placed on top of the arena. The camera was configured to send strobe pulses directly to the RZ10x digital input, enabling millisecond temporal alignment between video recordings and calcium traces. Both fluorescence streams and digital TTL synchronization pulses were sampled at ∼1017.3 Hz.

#### 7. Post-Mortem Histology

For verification of viral expression and fiber-optic placement, each implanted mouse was anesthetized using isoflurane. The mouse was then perfused with phosphate-buffered saline (PBS) and fixed in 4% paraformaldehyde (PFA). The optic fiber implant was gently extracted from its skull, and the brains were harvested and placed in 4% PFA for 48 hours, followed by sectioning into 50-µm slices in the horizontal axis using a VT1200s Leica vibratome. The slices were collected onto microscope slides and stained with DAPI (Fluoroshield with DAPI, histology mounting medium, Merck). Images were acquired using an Olympus VIA200 slide scanner and visualized with OlyVIA software. The slide scanner was equipped with a blue filter for DAPI staining and FITC for detecting GCaMP6f-expressing cells.

#### 8. Analysis

**Behavioral tracking.** Video recordings were analyzed using the TrackRodent software (https://github.com/shainetser/TrackRodent)^35^. The BlackMouseWiredBodyBased algorithm was applied to track the tethered subjects during the fiber photometry recordings. All further analyses were performed as in the previously established protocol^16^.

**Quantification of Behavioral Parameters.** All behavioral analyses were performed automatically using TrackRodentPopulationSummary software for untethered subjects and DeepPhenotyping software for tethered subjects^36,37^. The software continuously tracked positional trajectories and chamber exploration, identifying specific behavioral events. Investigation bouts were defined as the period from the subject’s initial mesh contact to disengagement.

The relative discrimination index (RDI) was calculated using the following formula, where Social and Object denote investigation times directed toward the social stimulus and object, respectively, within each test:

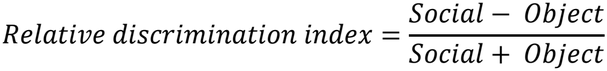

##### Arc and c-Fos analysis

Following automated detection and registration of Arc+ and c-Fos+ cells across 47 Allen-atlas-aligned brain regions, counts were normalized through a two-step procedure. First, raw regional counts were converted to counts per million (CPM) by using the formula mentioned in the Supplementary Table 1, S3, to correct for global labeling variations: CPM = (Raw_Region_Count / Total_Animal_Counts) x 1,000,000. Second, regional CPM values were divided by their stereotaxic anatomical volumes (mm^3^) to obtain normalized cell densities, with missing values excluded (for details, see Supplementary Table 1, S3; Sheet “fig2 cFOS and Arc”).

##### Fiber-photometry signal analysis

Raw photometry traces were preprocessed using custom MATLAB software^22^. To correct for photobleaching and motion artifacts, the 405 nm reference channel was fitted to the 465 nm calcium channel recording. Detrended signals were aligned with behavioral video recordings using timestamps from the digital port of the RZ10x system. To quantify mean signal amplitude over time, a two-step normalization procedure was employed. First, the detrended raw signal (sampling rate 1017.3 Hz) was segmented into 20-s time bins, and the AUC was quantified per bin and averaged across iSFC sessions. Second, AUC values across the 5-minute encounter were standardized to z-scores using the baseline mean and standard deviation derived from the 3-minute pre-encounter period prior to stimulus insertion. Behavioral events were synchronized and aligned with the fiber photometry recordings using custom MATLAB software (DeepPhenotyping)^36,37^. The software accounted for the respective sampling rates of the video tracking and calcium signal recordings, aligned the signals to the onset of each behavioral bout, and normalized the traces to z-scores (0.1-s bins) using the pre-event window (−5 to −1 s) serving as the baseline. For each animal, stimulus, and session, investigation bouts were averaged into a single peri-event time histogram (PETH) trace. The AUC and peak amplitude were quantified within 0–3 s after investigation onset (Figure 4). Mice with no social investigation bouts in a given session were excluded from the corresponding bout-aligned photometry analyses.

#### 9. Statistical analysis

To facilitate transparency, the raw data, comprehensive statistical parameters, and test results are provided in Supplementary Table 1, organized by their corresponding figures. Sample sizes for behavioral assays were determined using previously published statistical power calculations^38^. All formal statistical analyses were conducted in GraphPad Prism (v11.1.0). Normality of paired differences was assessed with the Shapiro–Wilk test; within-subject comparisons within a given panel were analyzed consistently using either two-tailed paired *t*-tests (when normality assumptions were met) or Wilcoxon signed-rank tests otherwise (for social vs. object behavior analysis in Figures 1B and S3A). The independent-group comparison of social investigation in Figure 2A used an unpaired t-test with Welch’s correction. Independent two-group comparisons for c-Fos and Arc analyses (Figures 2D–I and S2A–B) were evaluated using Mann–Whitney *U* tests; regional screening p-values are reported as nominal values. Designs with between- and within-subject factors (housing as a between-subject factor and stimulus as a within-subject factor) were analyzed using TMR-ANOVAs; for bout-aligned photometry analyses, animals lacking the required social investigation bouts were excluded from the corresponding session’s paired analysis. Because the study tested a small number of pre-planned, hypothesis-driven comparisons (e.g., housing differences within each stimulus), post hoc analyses were performed using uncorrected pairwise Fisher’s LSD tests. Unless otherwise stated, data are presented as violin distributions overlaid with boxplots (median, 25th–75th percentiles, and 1.5 × IQR whiskers) alongside individual subject points. In all figures, statistical annotations denote main effects of Housing (H), Stimulus (S), and interaction (H × S), with significance thresholds indicated as *\*p* < 0.05, \**\*p* < 0.01, *\*\*\*p* < 0.001, \*\*\*\**p* < 0.0001, and ns (*p* ≥ 0.05). Cross-session photometry comparisons (Supplementary Table 1, S5) were analyzed using a three-way mixed-effects repeated-measures ANOVA with Housing (GH vs. SI) as the between-subject factor and Session (PC, ER, LR) and Stimulus (CS− vs. CS+) as within-subject factors, with exact analyzed sample sizes (GH=n10, SI= n11) and full model statistics reported in Supplementary Table 1, S5. Complete test statistics (*F*, *t*, *W*, and *U* values), degrees of freedom, exact *p*-values, and methodological formulas are provided in Supplementary Table 1 (Sheet “fig1 Free behavior”: untethered and tethered behavioral cohorts; Sheet “fig2 cFOS and Arc”: c-Fos and Arc analyses).

## Declarations

### Declaration of generative AI uses

The authors used Google Gemini 4 Carbon to assist in drafting Python scripts for data visualization (peri-event time histograms, heatmaps, and violin-box plots). All generated visualization code and outputs were thoroughly reviewed, executed, and validated by the authors, who retain full responsibility for the data integrity and final results. ChatGPT (GPT-6 Astra) was used to improve the language, clarity, and academic tone of this manuscript. All AI-generated suggestions were reviewed and edited by the authors, who take full responsibility for the final content.

### Data availability

Processed data and all custom analysis codes will be openly archived on Zenodo upon acceptance of the paper.

## Acknowledgement

The authors gratefully acknowledge Boris Shklyar, Head of the Bio-Imaging Unit, for the expert technical assistance and instrument support throughout this study.

