## Supplementary figures for "Acute social isolation attenuates nucleus accumbens responses during social fear retrieval"

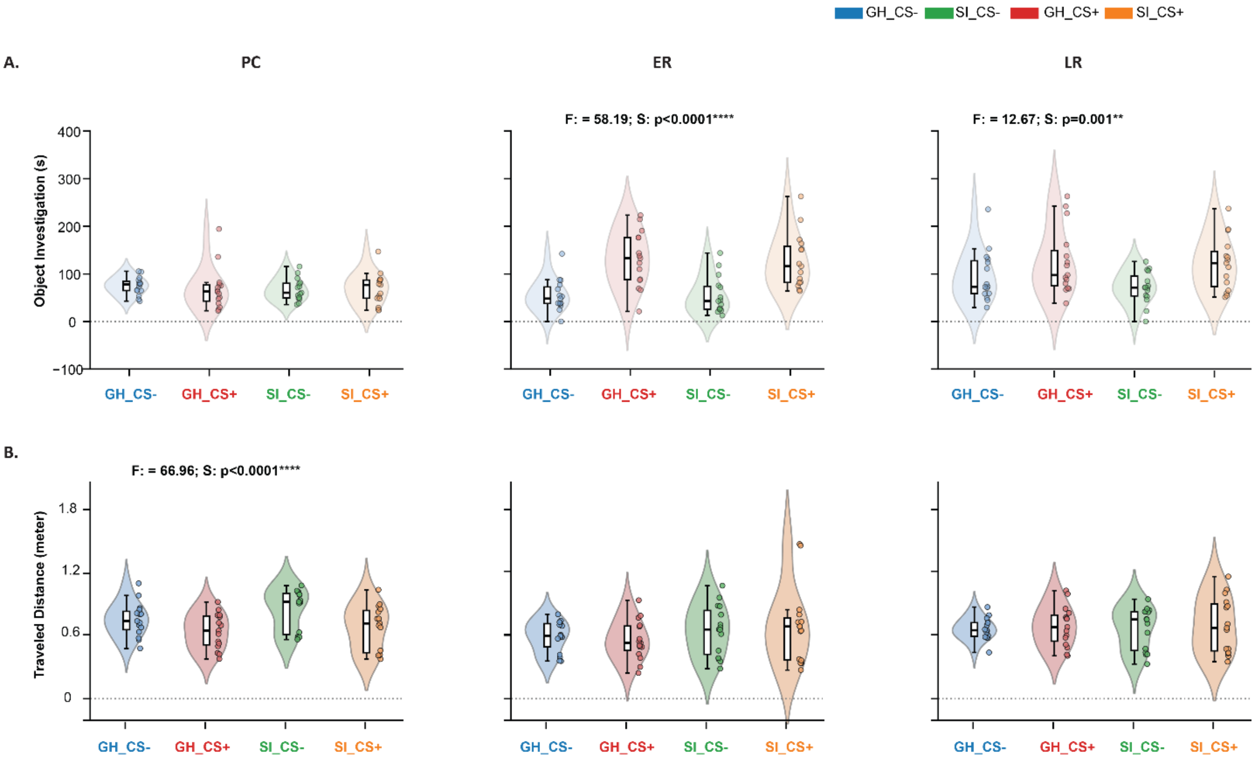



**Figure S1. Object investigation time and distance travelled during SFC has no major change.**

**(A) Object investigation time.** Total duration spent exploring the object stimulus across PC, ER, and LR in GH and SI mice exposed to paired CS− or CS+ testing.

**(B) Total traveled distance.** Overall distance traveled (meter) during PC, ER, and LR in GH and SI sessions.

Statistical annotations (panels A-B) above plots denote two-way mixed-design repeated-measures ANOVA (TMR-ANOVA) results (see Methods). Horizontal brackets denote pairwise *post hoc* Fisher’s LSD test.

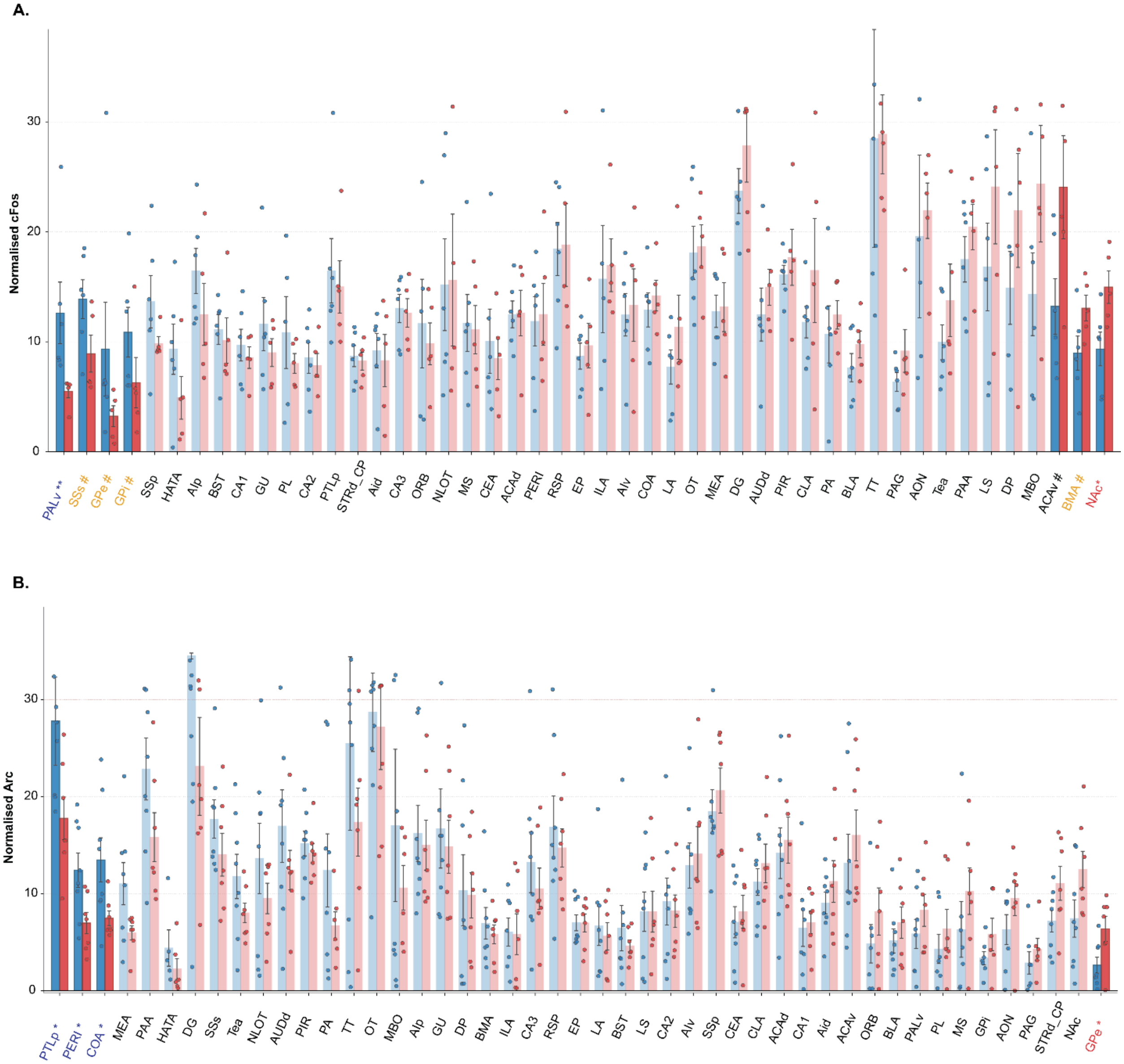



**Figure S2. Whole-brain activation c-Fos and Arc in GH mice following the LR phase of the SFC paradigm.**

**(A)** A bar chart displaying volume-normalized c-Fos+ (CS- N = 6, blue vs. CS+ N = 5, crimson) **(B)** Arc+ CS- N = 8 vs. CS+ N = 7) cellular density across all 47 anatomically defined brain regions in GH mice at LR, after exposure to either CS+ (red) or CS- (blue) conspecifics. Regions are ordered continuously along the horizontal axis according to their difference in between CS+ and CS- exposures. See also Supplementary Table 1.

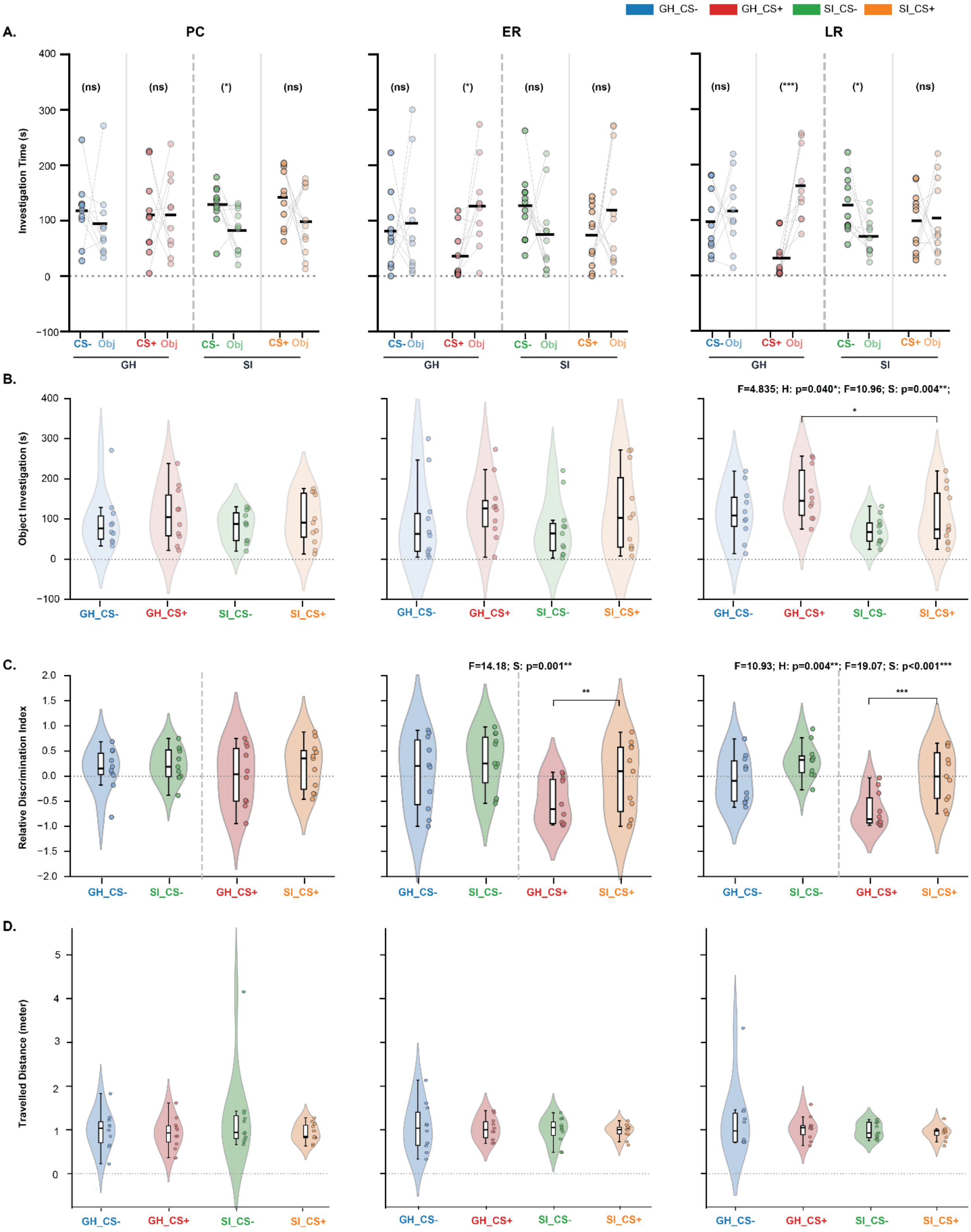


**Figure S3. Behavioral dynamics across sessions with tethered mice.**

**(A) Social and object investigation.** Within-subject paired comparison of total investigation time towards the social (left, dark circle) and object (right, light circle) stimuli across PC, ER, and LR in GH and SI mice exposed to CS- or CS+ conspecific (GH: $n = 10$, SI: $n = 11$). Horizontal black bars denote cohort means, and connecting gray lines represent individual paired subjects. Statistical comparisons were evaluated using a two-tailed paired Student’s t-test (or Wilcoxon signed-rank tests).

**(B) Object investigation time.** Time spent by tethered subject mice to explore the novel object across PC, ER, and LR sessions, for GH ($n = 10$) and SI ($n = 11$) mice.

**(C) Relative Discrimination Index (RDI).** RDI calculated across PC, ER, and LR.

**(D) Total distance traveled.** The distance traveled (meter) by the subjects across PC, ER, and LR sessions.

Statistical annotations (panels B-D) above plots denote TMR-ANOVA results (see Methods). Horizontal brackets denote pairwise post-hoc Fisher’s LSD test.

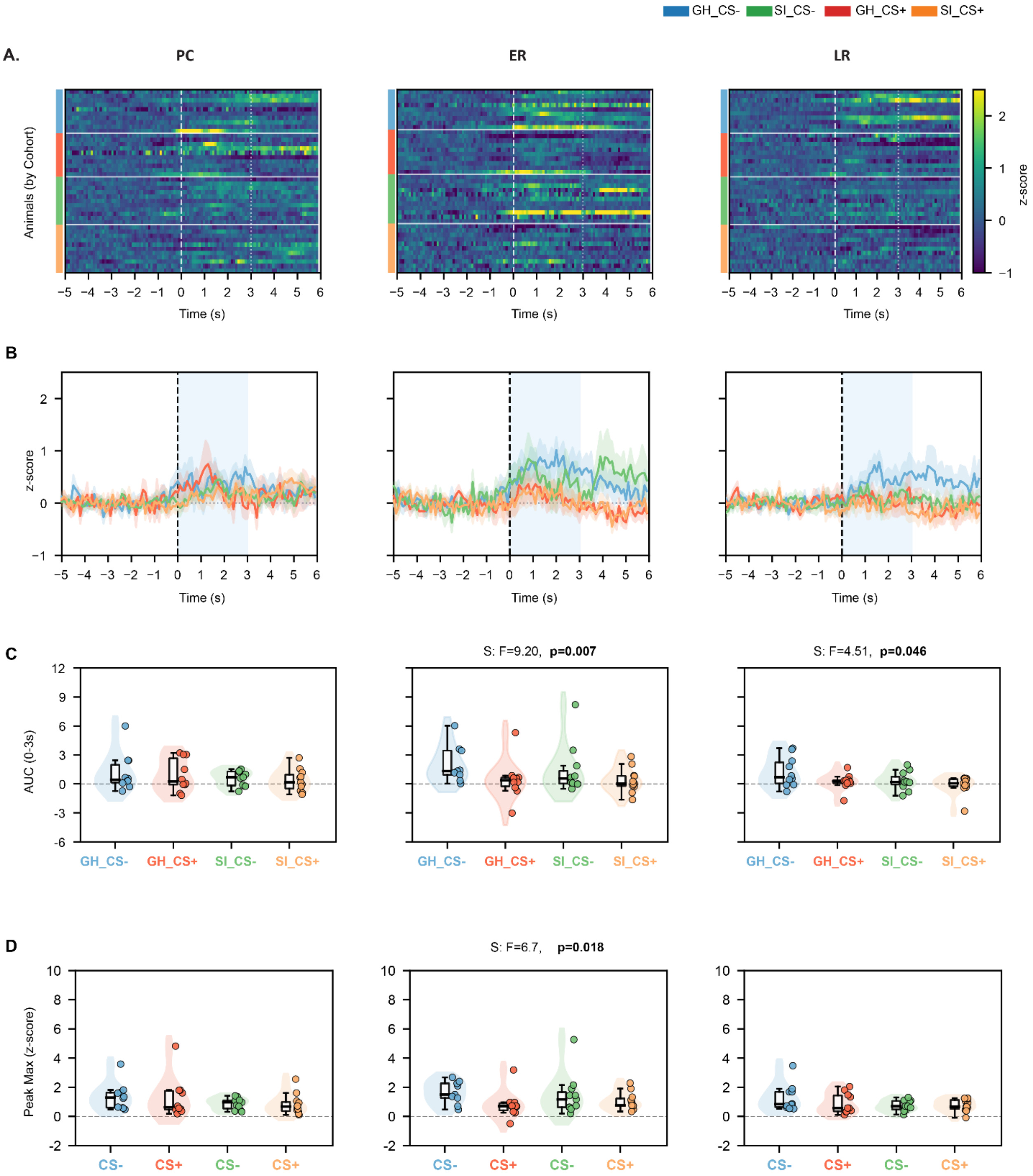


**Supplementary Figure 4. Acute social isolation does not alter calcium transient during object investigation across the SFC.**

**(A)** Heatmaps of normalized calcium responses to object investigation bouts (dashed vertical line, $t = 0$ s) during PC, ER, and LR sessions.

**(B)** Mean +/- sem calcium transients time-locked to object investigation bouts (time 0 marks the onset of the investigation bout) across the PC, ER, and LR sessions.

**(C)** Area under the curve (AUC, 0 to 3 s) during object investigation bouts across the PC, ER, and LR sessions.

**(D)** Maximal calcium amplitude value during the 0 to 3 s time window following object investigation bouts onset in PC, ER, and LR across GH and SI mice.

Statistical annotations (panels C-D) above plots denote TMR-ANOVA results (see Methods). Horizontal brackets denote pairwise post-hoc Fisher’s LSD test.
